# Charge Regulation in Ionizable Lipid Systems: Benchmarking Constant-pH Molecular Dynamics against Experimental Data

**DOI:** 10.64898/2026.12.21.775744

**Authors:** Akhil Sudarsan, Elija Bach, Nadine Schwierz

**Affiliations:** Institute for Physics, University of Augsburg, 86159 Augsburg, Germany

## Abstract

Protonation equilibria in systems containing interacting titratable groups are governed by their local electrostatic environment and can deviate substantially from the infinite-dilution limit, a phenomenon known as charge regulation. Constant-pH molecular dynamics (CpHMD) provides a molecular description of such effects, but its accuracy depends on methodological choices concerning the charge-neutralization scheme and the reference state used to parameterize the correction potential. Here, we benchmark CpHMD simulations against experimentally determined protonation states of an MC3/POPC monolayer at the air/water interface, a well-defined model system exhibiting strong charge regulation. We systematically investigate two charge-neutralization schemes and two reference states for determining the correction potential. The microscopic distribution of neutralizing charges has a pronounced effect on the protonation equilibrium: distributing the neutralizing charge over a global charge-pool produces a steep titration curve, whereas individual buffer-coordinates reproduce the reduced slope characteristic of charge regulation and agree with experiment and a theoretical charge-regulation model developed here specifically for the monolayer at the air/water interface. In contrast, correction potentials obtained from a neutral and an infinite-dilution reference yield similar protonation behavior for the present system, despite their different thermodynamic definitions. These results demonstrate that reproducing an apparent p*K*_a_ alone does not ensure an accurate description of the complete protonation equilibrium and highlight the importance of the microscopic distribution of neutralizing charges in CpHMD simulations.

## 1 Introduction

Protonation states play a central role in biomolecular structure and function. Changes in protonation can alter electrostatic interactions and thereby affect protein stability and folding, molecular recognition, and enzyme catalysis [1, 2]. In systems containing multiple interacting titratable sites, protonation equilibria are coupled to the local electrostatic environment and can deviate substantially from the infinite-dilution limit, a phenomenon known as charge regulation [3–5]. Such effects are particularly relevant for ionizable lipid systems, where protonation and molecular organization are strongly coupled, giving rise to pH-dependent structural transitions [6, 7]. This coupling was recently demonstrated experimentally for GM1-containing lipid monolayers, where the degree of deprotonation depends on lipid packing and the ionic environment [8]. The interplay between protonation and lipid organization is also central to the function of lipid nanoparticles (LNPs), where pH-dependent protonation maintains a low charge at physiological pH while promoting structural transitions and interactions with endosomal membranes upon acidification [6, 9, 10].

In conventional molecular dynamics (MD) simulations, protonation states are typically assigned prior to the simulation and remain fixed throughout the trajectory. However, the appropriate protonation states are often not known a priori and depend on the local molecular environment. Constant-pH molecular dynamics (CpHMD) addresses this limitation by allowing the protonation states to change dynamically at a specified pH, thereby coupling protonation equilibria to the molecular environment [11]. Different CpHMD approaches have been developed, which can broadly be divided into methods that sample discrete protonation states and continuous approaches in which protonation is represented by additional dynamical coordinates [11–13]. Initially developed primarily for proteins, CpHMD methods have subsequently been extended to lipid membrane systems and, more recently, to ionizable lipid systems and LNPs [14–17].

Recent applications of CpHMD to ionizable lipid systems have demonstrated its potential to resolve the coupling between protonation and lipid organization at molecular resolution. Following early applications to titratable lipid bilayers [14, 15], CpHMD has revealed environment-dependent shifts in the protonation equilibria of ionizable lipids and provided molecular insight into pH-dependent membrane remodeling [16]. More recently, applications to complex LNP systems have enabled the characterization of heterogeneous protonation states and pH-dependent structural changes within these assemblies [7, 17].

CpHMD simulations rely on an extended Hamiltonian that introduces additional terms to describe the pH-dependent protonation equilibrium. These terms are parameterized using experimental reference p*K*_a_ values and free-energy profiles calculated at the force field level and necessarily involve methodological choices. In particular, the correction potential compensates for the force-field contribution to the deprotonation free-energy profile in a chosen reference system, while charge-neutralization schemes determine how changes in the charge of titratable groups are neutralized in the simulation [18–21]. Since protonation equilibria are intrinsically coupled to the electrostatic environment and the spatial distribution of charge, these choices can directly affect the predicted protonation behavior. Careful benchmarking against experimentally determined protonation equilibria is therefore essential for establishing the accuracy of CpHMD simulations.

CpHMD methods have been extensively benchmarked for proteins, primarily through comparison of calculated and experimental p*K*_a_ values [22–27]. Quantitative experimental benchmarks are considerably more limited for lipid systems, although direct comparison with experimental titration behavior has been demonstrated for simpler lipid bilayers [14, 15]. For complex ionizable lipid and LNP systems, recent validation has largely relied on experimentally determined apparent p*K*_a_ values [7, 16, 17]. While the apparent p*K*_a_ characterizes the midpoint of the protonation transition, the complete titration curve additionally captures its shape and slope and therefore provides information on the collective protonation behavior of interacting titratable groups. Experimental measurements of such pH-dependent protonation curves remain scarce for ionizable lipid assemblies.

Here, we benchmark CpHMD simulations against experimentally determined protonation states of an MC3/POPC monolayer at the air/water interface. This system provides a particularly suitable benchmark because interactions between the ionizable lipids and image charge effects give rise to pronounced charge regulation and a titration behavior that deviates substantially from the Henderson–Hasselbalch predictions for the infinite dilution limit [28]. We systematically investigate how the treatment of charge neutrality and the choice of reference system used to determine the correction potential affect the predicted protonation equilibrium. By comparing the simulated protonation behavior directly with experiment and theory, we assess which methodological choices are required to accurately describe charge regulation in ionizable lipid assemblies.

## 2 Methods

### Model system

The system consists of an MC3/POPC monolayer at the air/water interface with a molar ratio of 1:4. This system was previously characterized by combining scattering experiments with MD simulations [28], providing experimental reference values for the area per lipid (*A*_lip_) and the MC3 protonation degree at pH 5 and 7.5.

MC3 is the only titratable lipid and undergoes the acid-base equilibrium (Fig. 1A)

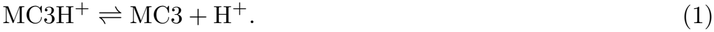

**Figure 1.**
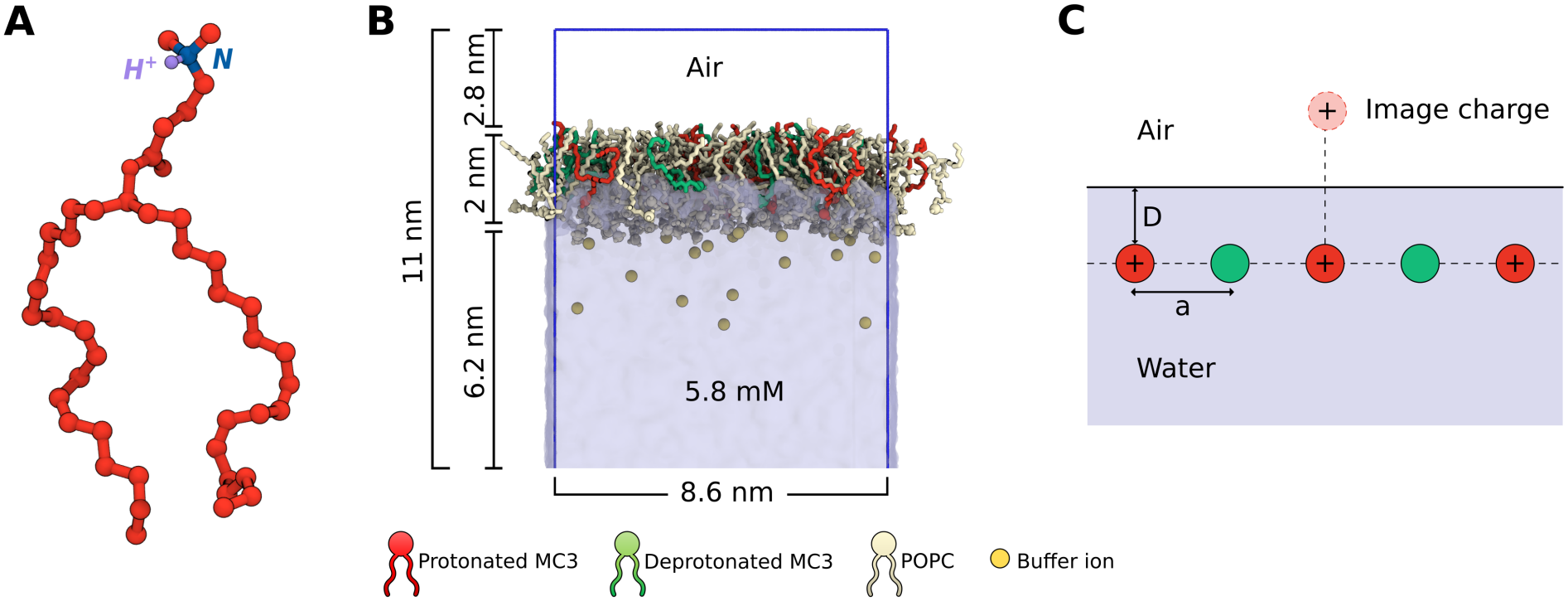
Simulation setup and theoretical model for charge regulation in MC3/POPC monolayers. **(A)** MC3 lipid showing the titratable nitrogen (blue) and proton (purple). **(B)** MC3/POPC monolayer at the air/water interface used for the CpHMD simulations. Protonated and deprotonated MC3 are shown in red and green, respectively, POPC in white, buffer ions in yellow, and water in purple. **(C)** Two-dimensional charge-regulation model of the MC3 monolayer. Protonated and deprotonated MC3 sites are shown in red and green, respectively. The sites are separated by a lateral distance *a* and located at a distance *D* from the air/water interface.

At infinite dilution, where interactions between ionizable molecules can be neglected, the protonation degree can be described by the Henderson–Hasselbalch equation,

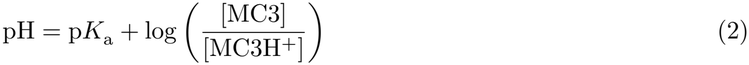

where p*K*_a_ = 9.4 is the experimental intrinsic p*K*_a_ of MC3 at infinite dilution [29]. In the monolayer model system (Fig. 1B), interactions between the titratable sites as well as image-charge effects contribute to the protonation equilibrium and substantially alter the protonation degree [28]. The MC3/POPC monolayer therefore provides a well-defined system for benchmarking the constant-pH simulation methodology against experimental data and for identifying suitable simulation settings.

### Charge-regulation model of MC3 protonation

We developed a theoretical model of MC3 protonation in an interfacial monolayer based on an Ising-type charge-regulation model introduced by Netz and co-workers [5, 30, 31]. The model was extended to a two-dimensional lattice of titratable sites representing the MC3 headgroups in the monolayer (Fig. 1C). Electrostatic interactions between protonated sites were treated within the Debye–Hückel approximation, including the dielectric image-charge contribution arising from the air/water interface. The average distance of the titratable sites from the dielectric interface was used as the only adjustable parameter. A complete description and derivation of the model are provided in the Supporting Information.

### Constant pH methodology

Constant-pH molecular dynamics (CpHMD) simulations were performed using the continuous *λ*-dynamics formalism originally introduced by Kong and Brooks [32] and subsequently extended to explicit-solvent simulations by Donnini *et al*. [18]. Specifically, we employed the charge-interpolation CpHMD implementation in GROMACS developed by Aho *et al*. [20], in which the protonation states are represented by continuous *λ* coordinates that evolve as additional dynamical degrees of freedom.

The corresponding extended Hamiltonian is given by

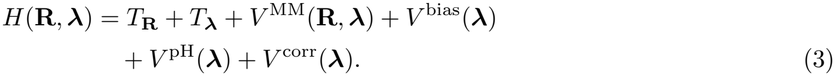

Here, **R** denotes the Cartesian coordinates of all atoms, and ***λ*** comprises the titration coordinates of the MC3 lipids and the auxiliary buffer coordinates used for charge neutralization. *T*_**R**_ and *T*_***λ***_ denote the kinetic energies associated with the atomic and *λ* coordinates, respectively. The molecular mechanics potential *V* ^MM^(**R, *λ***) is evaluated using linearly interpolated partial charges,

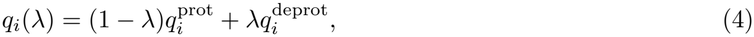

where *λ* = 0 and *λ* = 1 correspond to the protonated and deprotonated states, respectively. The pH-dependent contribution is given by

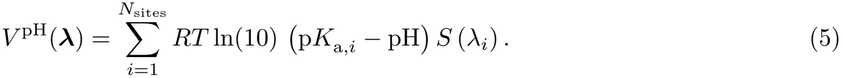

The *λ* dependence for the pH potential comes from the step function *S*(*λ*_*i*_) defined in Aho *et al*. [20]. *V* ^pH^ accounts for the coupling to the proton reservoir at a specified pH, while *V* ^bias^ favors sampling of the physical charge states. *V* ^corr^ accounts for the free energy profile associated with changing the protonation state in a chosen reference system at the force-field level.

In this work, we compare two parameterization strategies for the correction potential *V* ^corr^ and two charge-neutralization strategies and assess their effects on the predicted protonation behavior of the monolayer and the agreement with experimental data.

### Charge-neutralization strategies

Changes in the protonation state alter the net charge of the titratable system. Although Ewald-based electrostatics can be applied to non-neutral periodic systems, the resulting free energies are subject to finite-size artifacts that depend on the system geometry and dielectric environment [33–35]. Such artifacts can be corrected analytically in simple systems, but are difficult to account for in spatially heterogeneous and dynamically fluctuating electrostatic environments. Therefore, overall charge neutrality is typically maintained in explicit-solvent CpHMD approaches using auxiliary *λ*-dependent buffer ions [19–21].

Note that we refer to these auxiliary charge-neutralizing particles as buffer ions following established terminology in the CpHMD literature. However, they should not be confused with chemical buffer species in the conventional sense: rather than stabilizing the pH through reversible proton uptake and release, their role is to neutralize changes in the net charge associated with protonation-state transitions.

In our monolayer system, each MC3 lipid was assigned an individual titration coordinate 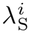. To neutralize the MC3 charge, the buffer ions interpolate from *−*1*e* at *λ*_B_ = 0 to zero charge at *λ*_B_ = 1. The number of buffer ions *N*_B_ was set equal to the number of titratable MC3 lipids (*N*_B_ = *N*_sites_ = 40).

In the following, we compared two charge-neutralization schemes that differ in the number of independent buffer coordinates (Fig. 2).

**Figure 2.**
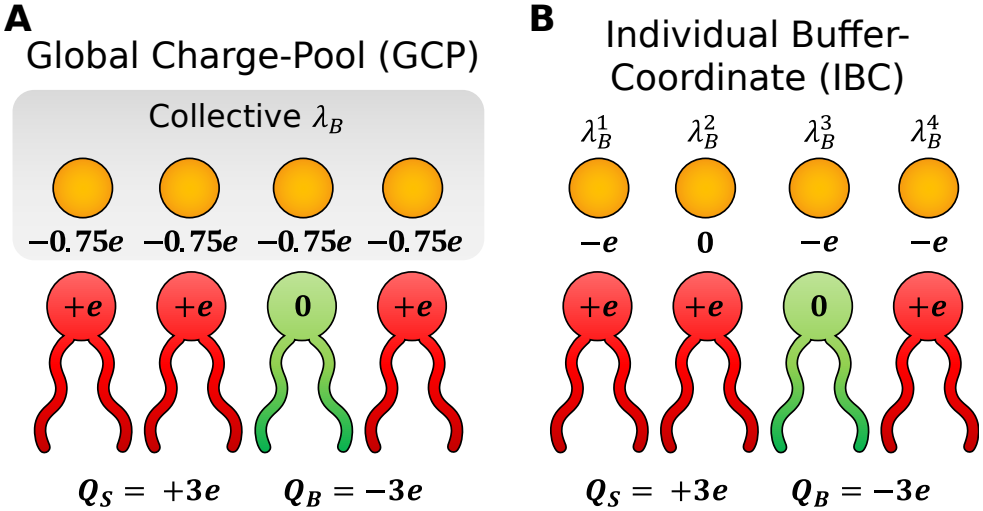
Charge-neutralization schemes. Schematic representation for a model containing three protonated (red) and one deprotonated (green) ionizable lipid, with an equal number of buffer ions. **(A)** Global charge-pool (GCP) scheme: all buffer ions share a single collective coordinate *λ*_B_, distributing the neutralizing charge uniformly over the buffer population. **(B)** Individual buffer-coordinate (IBC) scheme: each buffer ion has an independent coordinate 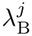, allowing the neutralizing charge to be distributed among individual buffer ions. An additional double-well biasing potential promotes sampling of the charged and neutral end states.

#### Global charge-pool scheme (GCP)

In the first implementation, all buffer ions share a single collective coordinate *λ*_B_, as in the CpHMD framework of Aho *et al*. [20]. The neutralizing charge is therefore distributed uniformly among all buffer ions. Consequently, all buffer ions carry the same, generally fractional, charge at a given time. We refer to this implementation as the *global charge-pool* (GCP) scheme (Fig. 2A). Charge neutrality is enforced through

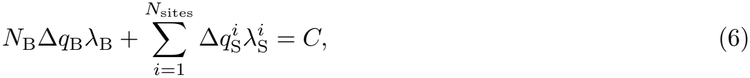

where Δ*q* = *q*^deprot^ *− q*^prot^ represents the charge difference between the uncharged and charged states of the titratable site or the buffer ion and C represents the constraint, which in our case is to maintain charge neutrality.

#### Individual buffer-coordinate scheme (IBC)

In the second implementation, each buffer ion was assigned an independent buffer coordinate 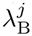. This approach follows the individual-buffer representation considered by Donnini *et al*. [19], and we introduce an additional double-well biasing potential for each buffer coordinate to promote sampling of the physically relevant charged states. We refer to this implementation as the *individual buffer-coordinate* ( IBC) scheme ( Fig. 2B). As in Donnini *et al*., the buffer ions do not represent a physical acid-base equilibrium. Their p*K*_a_ parameter was set equal to the simulation pH, p*K*_a,*B*_ = pH, so that the pH-dependent term does not favor either buffer state. The buffer double-well potential had the same functional form as that used for MC3 and favored the charged and neutral end states.

Overall charge neutrality was enforced by constraining the sum of the MC3 and buffer coordinates,

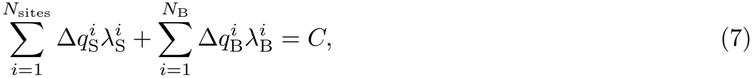

In contrast to the GCP scheme, the buffer ions in the IBC scheme can change their charge states independently and predominantly sample integer-charge states. We additionally tested the direct buffer-coupling scheme proposed by Wallace and Shen [36], in which each buffer ion is coupled to an individual titratable site through a charge constraint. Although this scheme captures the shift in the apparent p*K*_a_, it fails to reproduce the reduced slope of the experimental titration curve and was therefore not pursued further. Details are provided in the Supporting Information.

### Determination of the correction potential

The correction potential *V* ^corr^(*λ*) compensates for the free-energy changes arising from the transformation between the protonated and deprotonated force-field representations in a chosen reference system. It is parameterized such that, in a chosen reference system at pH = p*K*_a_, no thermodynamic preference exists between the protonated and deprotonated states. Moreover, in *λ*-dynamics-based CpHMD, the correction potential is typically chosen to yield a flat free-energy profile along ***λ*** at pH = p*K*_a_ in the absence of the biasing potential [18, 20]. Importantly, the resulting correction potential depends on the choice of reference system. Here, we investigated two reference-state definitions: the experimentally defined infinite-dilution reference state and a charge-neutral reference system.

#### Infinite-dilution correction potential (infinite-dilution reference)

We first considered the experimentally defined thermodynamic reference state, namely the protonation equilibrium of an isolated ionizable lipid molecule at infinite dilution. This represents a natural reference for the correction potential because the intrinsic experimental p*K*_a_ is defined under infinite-dilution conditions. Thus, the correction potential is directly parameterized against the same thermodynamic reference state as the experimental p*K*_a_. We refer to this approach as the *infinite-dilution reference*.

In this scheme, the correction potentials for MC3 and the buffer ions are parameterized independently using two isolated systems. Since these isolated systems carry a net charge for part of the ***λ*** range, their free-energy profiles are affected by finite-size artifacts arising from the treatment of electrostatics under periodic boundary conditions. Such finite-size effects in charged systems have been extensively characterized, and analytical correction schemes have been developed to account for these effects [37, 38]. We applied the finite-size correction for single-ion solvation free energies given by Horinek et al.[39], based on previous treatments of finite-size effects in periodic ionic solvation[38, 40]

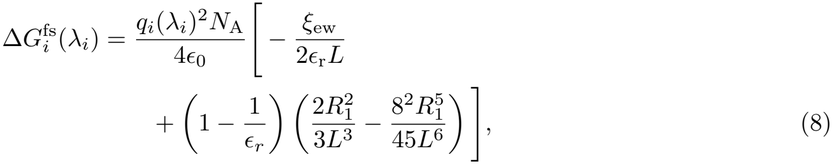

where *ξ*_ew_ is the Wigner potential, *L* is the box length, *ϵ*_0_ is the vacuum permittivity, *ϵ*_r_ is the relative dielectric constant of the solvent and *R*_1_ is the effective radius of the charged groups, determined from the position of the first peak of radial distribution function between the charged group and the oxygen atom of the solvent [39].

The finite-size-corrected correction potentials for MC3 (S) and the buffer ion (B) are obtained as

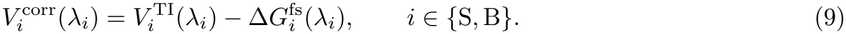

A schematic overview of the *infinite-dilution reference* workflow is provided in the Supporting Information (Fig. S1). Note that, despite its direct connection to the experimental definition of the intrinsic p*K*_a_, the infinite-dilution reference is not used in current *λ*-dynamics-based CpHMD approaches, which instead employ charge-neutral reference systems, as described below.

#### Neutral reference correction potential (neutral reference)

The second approach follows the charge-neutral reference-state definition used in *λ*-dynamics-based CpHMD [19, 20]. Here, the correction potential is calculated in a box containing the titrable group and an auxiliary buffer ion, such that the total charge remains constant throughout the transformation. This avoids finite-size artifacts associated with a net charge under periodic boundary conditions. Importantly, this charge-neutral system represents a different thermodynamic reference state from an isolated MC3 molecule at infinite dilution, as defined above. The titrable group and the buffer ion interact directly and through solvent-mediated interactions, contributing to the calculated free-energy profile. We refer to the correction potential obtained from this reference system as the *neutral reference*.

Note that in some CpHMD approaches, distance restraints have been employed in the calculation of the correction potential to avoid interactions between buffer ions and titratable sites [19, 20]. However, such restraints restrict the accessible configurational phase space and contribute to the free energy [41, 42] such that a restraint free energy profile is not equivalent to the infinite-dilution reference state.

### Simulation protocol

All simulations were performed using the constant pH implementation of GROMACS developed by Aho *et al*. [20].

#### Force fields

MC3 was treated as the only titratable lipid species with a p*K*_a_ of 9.4 [43]. The partial charges of the headgroup atoms were coupled to the corresponding *λ* coordinate, whereas all remaining bonded and non-bonded force-field parameters were identical for the protonated and deprotonated states. MC3 was described using the force field parameters developed and validated in our previous work [44]. For POPC, the AMBER Lipid17 force field, an extension of the modular Lipid14 force field [45] was used, OPC water model for water [46], and the Mamatkulov–Schwierz ion parameters for sodium and chloride ions [47], which show reasonable transferability from TIP3P to OPC water [48]. Buffer ion parameters were derived from the chloride ion parameters and changed continuously from a charge of *−*1*e* at *λ* = 0 to zero charge at *λ* = 1.

In lipid systems, neutral buffer ions may partition into the hydrophobic membrane region unless their interactions with nonpolar groups are modified. Previous CpHMD approaches have addressed unfavorable buffer partitioning by using negative Lennard-Jones *σ* parameters for the buffer ions [7, 20, 21]. Rather than assigning a nonphysical negative *σ* parameters, we follow previous work on ion-pairing [49] and modify the Lorentz-Berthelot combination rule for buffer–solute interactions according to

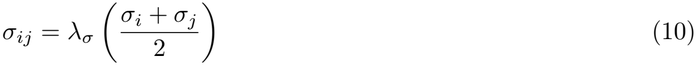

where *i* denotes a buffer ion and *j* any non-water atom. The scaling factor was set to *λ*_*σ*_ = 2, whereas buffer–water interactions retained the standard Lorentz-Berthelot combination rule.

#### Correction potential

Following previous work [18, 19, 21], the correction potentials were determined in two steps: an initial prior obtained by thermodynamic integration (TI) and subsequent iterative refinement. For the neutral reference, the system consisted of one MC3 molecule and one buffer ion in a cubic water box with a side length of 6 nm. During TI, MC3 was placed at the center of the simulation box and the buffer ion was restrained near a box vertex to maximize their separation. For the infinite-dilution reference, MC3 and the buffer ion were parameterized independently in separate water boxes. The resulting free-energy profiles were corrected for finite-size effects according to eqs. (8) and (9). For both correction schemes, independent TI simulations of 1 ns were performed at fixed *λ* values ranging from *−*0.1 to 1.1 in increments of 0.05. The resulting free-energy gradients, *∂V* ^corr^*/∂λ*, were integrated to obtain initial estimates of *V* ^corr^(*λ*). In the second step, the correction potentials were refined iteratively. We refer to this step as experimental validation because the experimentally determined p*K*_a_ defines the thermodynamic reference condition. At pH = p*K*_a_, the infinite-dilution system should exhibit no preference along the *λ* coordinate in the absence of the biasing potential. Accordingly, CpHMD simulations of the respective two reference systems were performed at pH = p*K*_a_ with the biasing potential disabled. Following the typical protocol for the neutral reference, the distance restraint between MC3 and the buffer ion employed during TI was removed during these validation simulations [21]. Deviations from a flat *λ* distribution were converted into additional free-energy corrections by Boltzmann inversion and added to the correction potential. Two iterations of the procedure were sufficient to yield a flat *λ* distribution, with three replicas of 50 ns each per iteration. Finally, *∂V* ^corr^*/∂λ* was represented by a seventh-order polynomial for use in the CpHMD production simulations.

#### Monolayer setup

For the monolayer at the air/water inteface, the initial configuration was generated using Packmol [50] and consisted of two identical MC3/POPC monolayers at a molar ratio of 1:4, oriented parallel to the *XY* plane. The two monolayers enclosed an approximately 12 nm thick water slab, while approximately 3 nm thick vacuum regions on either side represented the air phase (Fig. 1B). To ensure consistency with the experimentally determined area per lipid (0.73 nm^2^ at pH 5 and 0.75 nm^2^ at pH 7.5 [28]), the lateral box dimensions were adjusted to match an average *A*_lip_ of 0.74 nm^2^. One buffer ion was introduced for each titratable MC3 lipid, resulting in 40 titratable lipids and 40 buffer ions. Sodium and chloride ions were added to obtain a salt concentration of 5.8 mM as in the experiments [28].

The system was first energy minimized using the steepest-descent algorithm and subsequently equilibrated for 50 ns using the velocity-rescale thermostat at 293.15 K, with a coupling time constant of 1 ps. During equilibration, semi-isotropic pressure coupling was employed using the Berendsen barostat with a coupling time constant of 1 ps. The system was then subjected to a 150 ns simulation using the Parrinello–Rahman barostat with a coupling time constant of 5 ps. Pressure coupling was applied only in the lateral (*XY*) directions, while the box dimension normal to the interface (*Z*) was kept fixed to maintain the air/water interface. The lateral and normal compressibilities were set to 4.5*×*10^*−*5^ and 0, respectively. A representative configuration was selected from the equilibrated system as the starting structure for the CpHMD simulations, which were performed in the NVT ensemble. All simulations were performed using an integration time step of 2 fs.

Non-bonded interactions were calculated using a Verlet neighbor-list scheme, with the neighbor list updated every 20 steps and a neighbor-list cutoff of 1.2 nm. Long-range electrostatic interactions were treated using the Particle Mesh Ewald (PME) method, with a real-space cutoff of 1.2 nm, PME interpolation order of 4, and Fourier grid spacing of 0.14 nm. Van der Waals interactions were truncated at 1.2 nm. All covalent bonds involving hydrogen atoms were constrained using the LINCS algorithm.

#### Simulation details

CpHMD simulations were performed under NVT conditions to preserve the experimental *A*_lip_ using the general simulation parameters as described above. Simulations were carried out using both charge-neutralization schemes (GCP and IBC) and both correction potential parameterizations (infinite-dilution and neutral reference) at pH 4.0, 5.0, 6.0, 7.5 and 8.0. For each combination of pH, charge-neutralization scheme, and correction potential, a 500 ns CpHMD simulation was performed. The final conformation from each 500 ns simulation was subsequently used to initiate three independent 200 ns simulations, which were used for analysis. The *λ* coordinates were assigned a fictitious mass of 5 amu following Aho *et al*. [20] and updated every 500 integration steps. Unless otherwise stated, the default double-well biasing potential height of 7.5 kJ mol^*−*1^ proposed by Aho *et al*. [20] was used for both MC3 and the buffer ion. To assess the influence of the biasing potential on the protonation states, additional simulations employing the IBC scheme were performed applying biasing potential heights of 12.5 and 17.5 kJ mol^*−*1^ to the buffer ions. MC3 lipids with *λ <* 0.2 were classified as protonated, whereas residues with *λ >* 0.8 were classified as deprotonated. The mean degree of protonation was calculated as the fraction of protonated titratable residues among all residues classified as either protonated or deprotonated, averaged over time and across the three individual 200 ns CpHMD simulations. Simulation trajectories were analyzed using the GROMACS constant-pH analysis tools together with custom analysis scripts based on MDAnalysis [51, 52]. Molecular graphics were generated using VMD [53]. The structure, topology and MD parameter files required to start the CpHMD simulation are available at https://git.rz.uni-augsburg.de/cbio-gitpub/cphmd-monolayer.

#### Structural comparison of CpHMD and conventional MD simulations with experiment

To provide a structural benchmark for CpHMD, we performed conventional MD simulations following the experimentally informed simulation protocol of Grava *et al*. [28], employing the TIP3P water model. Both the MC3 protonation degree and the area per lipid were fixed at their experimental values (67.5% and 0.73 nm^2^ at pH 5, and 14.5% and 0.75 nm^2^ at pH 7.5). In contrast, the CpHMD simulations employed only the average experimental *A*_lip_ of 0.74 nm^2^, with the protonation equilibrium determined directly from the simulations, as described above. GIXOS profiles were calculated from both sets of trajectories following the procedure described by Grava *et al*. [28] and compared with the experimental profiles.

## 3 Results and discussion

The aim of this work is to benchmark CpHMD simulations against experimental data for a well-defined model system and to identify simulation settings that accurately reproduce its pH-dependent behavior. We use an MC3/POPC monolayer at the air/water interface, which exhibits non-trivial charge regulation arising from interactions between the ionizable lipids and image charge effects. We systematically assess how the charge-neutralization scheme and correction potential reference state affect the predicted protonation equilibrium.

### Charge regulation in an MC3/POPC monolayer at the air/water interface

We first examine the pH-dependent protonation of MC3 in the monolayer and establish how charge regulation modifies its titration behavior compared with the infinite-dilution limit. Experimental measurements show a pronounced pH dependence, with the degree of MC3 protonation decreasing from 67.5% at pH 5 to 14.5% at pH 7.5 (Fig. 3). This behavior differs markedly from MC3 at infinite dilution. Here, the Henderson–Hasselbalch equation predicts almost complete protonation at both pH values (Fig. 3).

**Figure 3.**
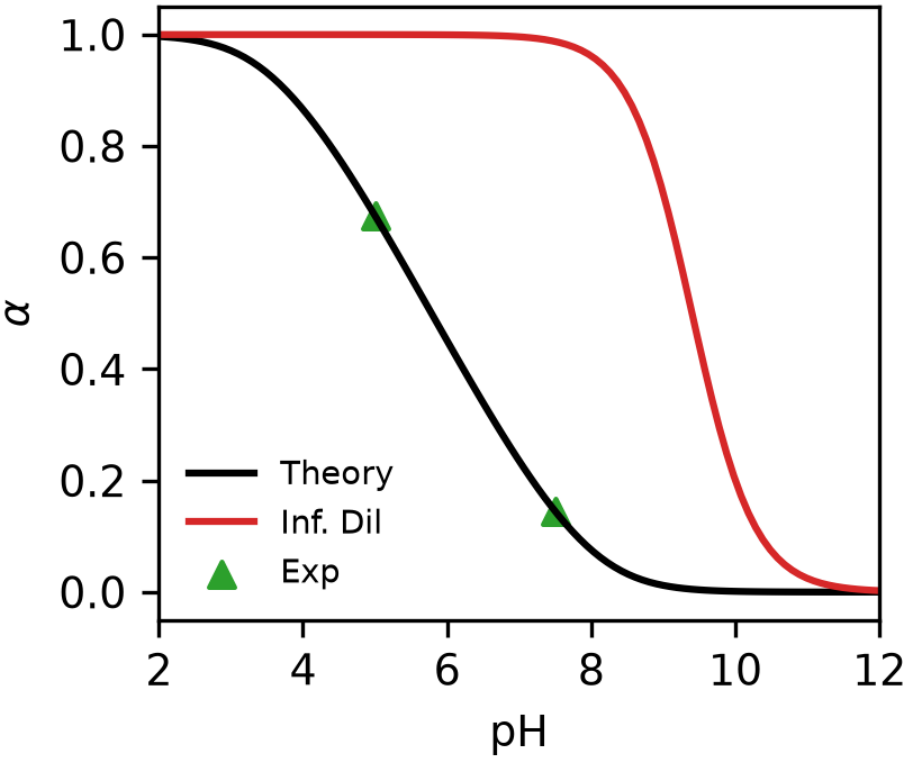
Charge regulation in an MC3/POPC monolayer at the air/water interface. pH-dependent protonation of MC3 at infinite dilution (red), determined experimentally in the monolayer (green), and predictions from the theoretical charge regulation model (black).

The experimental data reveal two characteristic consequences of embedding the ionizable lipid in the dense monolayer. First, the titration equilibrium is shifted toward lower pH relative to the intrinsic p*K*_a_. Environment-dependent shifts in the apparent p*K*_a_ of ionizable lipids are well established experimentally, with membrane incorporation, membrane composition, and the local concentration of titratable lipids substantially altering their protonation equilibria [54, 55]. Second, the titration curve is considerably less steep than the infinite-dilution limit. Thus, its behavior cannot be described by a simple shift of the intrinsic p*K*_a_. Electrostatic repulsion between protonated MC3 molecules increasingly disfavors further protonation as the monolayer becomes charged, while the dielectric discontinuity at the air/water interface introduces additional image-charge effects. Such coupling between protonation equilibria and the local electrostatic environment is characteristic of charge regulation in systems with interacting titratable groups[3, 5, 56].

Both effects are well captured by our two-dimensional charge-regulation model. The mean-field prediction (Fig. 3) reproduces both the shift and the reduced slope of the experimental titration behavior using only the distance of the titratable sites from the interface as adjustable parameter.

In summary, the MC3/POPC monolayer provides an ideal model system for benchmarking whether CpHMD simulations can reproduce experimentally observed and theoretically predicted charge regulation behavior.

### Influence of the charge-neutralization strategy

We next examine how the representation of the neutralizing charge affects the protonation behavior. Although both the global charge-pool (GCP) and individual buffer-coordinate (IBC) schemes maintain overall charge neutrality, they differ fundamentally in the microscopic distribution of the neutralizing charge. In the GCP scheme, the charge is distributed uniformly over all buffer ions, resulting in fractional charges at intermediate protonation states. In contrast, the independent coordinates and biasing potentials employed in the IBC scheme favor predominantly neutral or fully charged buffer particles (Fig. 4A).

**Figure 4.**
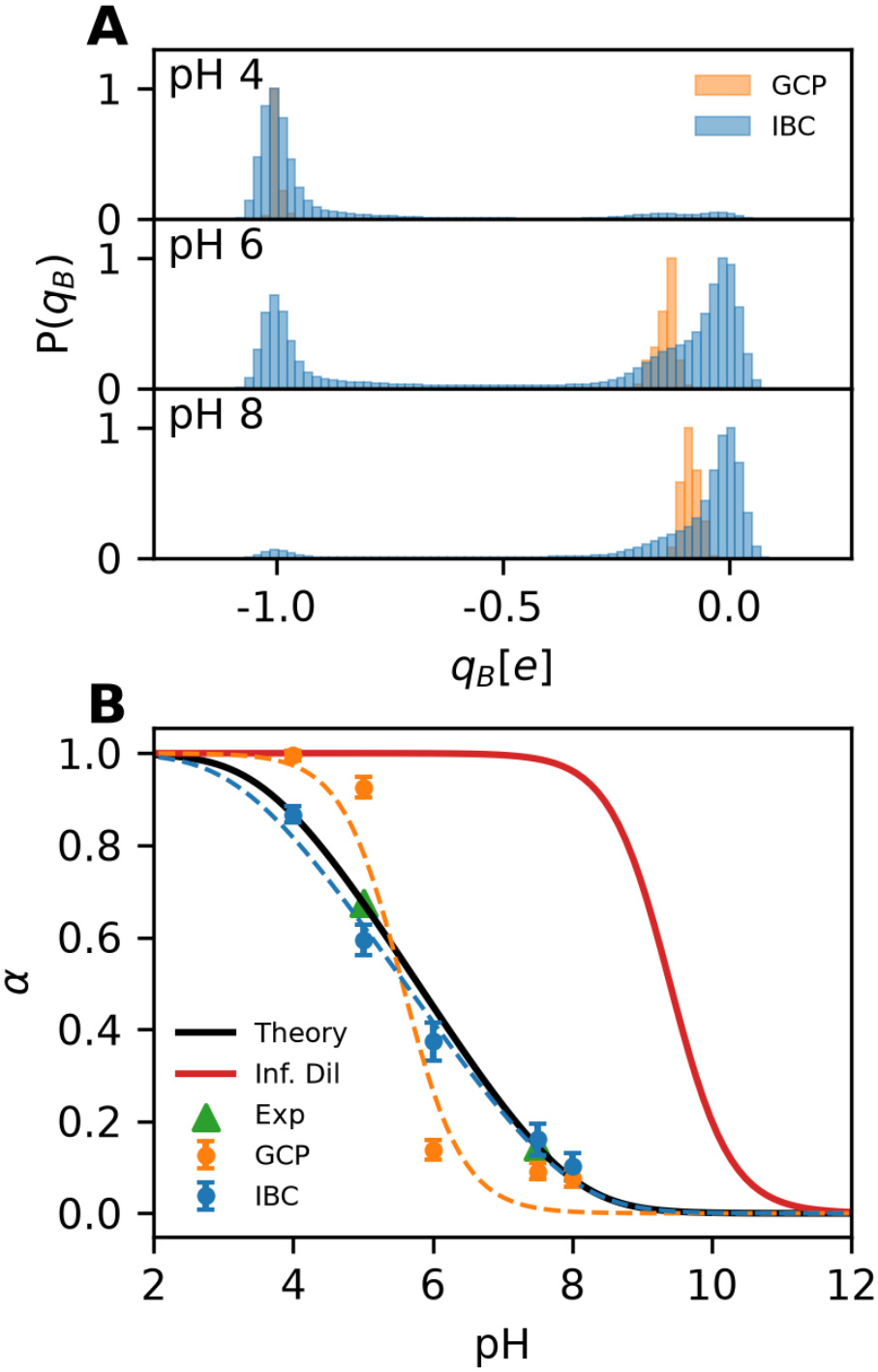
Influence of the charge-neutralization scheme on MC3 protonation. **(A)** Probability distributions of the buffer charge *q*_B_ for the global charge-pool (GCP, orange) and individual buffer-coordinate (IBC, blue) schemes at pH 4, 6, and 8. **(B)** MC3 titration curves obtained with GCP and IBC compared with experiment (green), the charge regulation model (black), and the Henderson–Hasselbalch prediction for isolated MC3 at infinite dilution (red). Apparent p*K*_a_ and dashed lines connecting the simulation data are obtained from the charge regulation model.

This difference is most pronounced at intermediate pH, where the fractional charge distribution in GCP generates a different electrostatic environment than the discrete charge states in IBC. Consistent with this distinction, the two schemes yield markedly different titration behavior (Fig. 4B). The GCP scheme produces a steep titration curve similar to the infinite-dilution behavior, whereas the IBC scheme captures the reduced slope characteristic of charge regulation and is consistent with the experimental data and theoretical prediction.

The influence of charge neutralization on protonation equilibria has been recognized in previous CpHMD studies.

Coupling protonation states of individual titratable sites to charge-neutralizing ions was shown to improve calculated p*K*_a_ values [36], while Donnini *et al*. introduced auxiliary proton buffers that collectively neutralize charge fluctuations of the titratable system through a charge constraint [19]. The latter approach forms the basis of the collective buffer scheme used in the GROMACS CpHMD implementation [20, 21].

Importantly, the parametrization and distribution of buffer charges can alter the local electrostatic environment and thereby influence protonation equilibria, emphasizing that charge neutralization is not merely a technical requirement for maintaining neutrality [21]. In a physical buffer, individual molecules occupy discrete protonation states; the IBC scheme more closely resembles this microscopic charge distribution, although the auxiliary particles used here are not intended to represent the experimental buffer chemically. Notably, both neutralization schemes predict a similar apparent p*K*_a_ of approximately 5.5–5.6, while differing substantially in the shape of the titration curve (Fig. 4B). Agreement in the apparent p*K*_a_ alone is therefore insufficient to validate the protonation behavior predicted by CpHMD. For the MC3/POPC monolayer, the IBC scheme captures both the position and the reduced slope of the experimental titration curve.

### Influence of the correction-potential reference state

The correction potential depends on the reference system used for its parameterization. The neutral reference, commonly employed in *λ*-dynamics CpHMD simulations, uses a charge-neutral system containing the titratable molecule and a neutralizing buffer ion [18, 20]. The infinite-dilution reference directly corresponds to the experimental reference state, in which the intrinsic p*K*_a_ is defined for a titrable molecule at infinite dilution.

Although these two references represent thermodynamically distinct states, the resulting correction potentials are similar for MC3 (Fig. 5A,B): The two correction potentials for the lipid and the buffer differ by less than 0.7 k_B_T over the entire *λ* range. Hence the resulting titration curves for the MC3 monolayer system are similar despite the fundamentally different definitions of the reference state (Fig. 5C).

**Figure 5.**
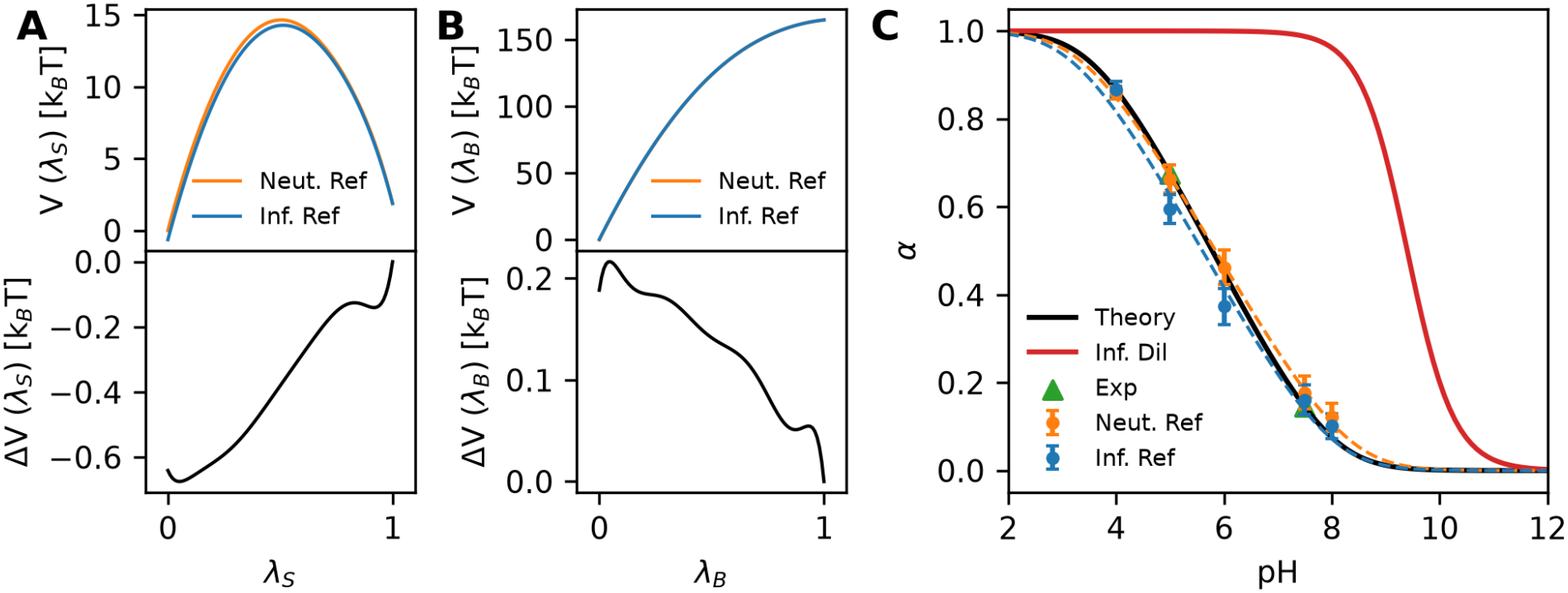
Influence of the correction-potential reference state on the predicted protonation behavior. Correction potentials obtained using the neutral reference (orange) and infinite-dilution reference (blue) for **(A)** MC3 and **(B)** the buffer ion. The lower panels show the difference between the two correction potentials. **(C)** Corresponding MC3 titration curves compared with experimental protonation (green), the theoretical prediction (black), and Henderson–Hasselbalch prediction for infinite dilution (red). Apparent p*K*_a_ and dashed lines connecting the simulation data are obtained from the charge regulation model.

The close agreement observed here should not be expected to hold generally, as the difference between the two reference states depends on the specific titratable molecule and its interactions with the buffer ion. In the absence of restraints, the free-energy difference between the neutral and infinite-dilution reference states corresponds to the free energy of separating the titratable molecule and the buffer ion to infinite distance, including direct electrostatic and short-range interactions as well as solvent-mediated contributions. The magnitude of this contribution is inherently system dependent and may therefore be substantially larger for other systems. Interactions between the titratable group and the buffer ions have been recognized as a source of artifacts in explicit-solvent CpHMD. Previous approaches have attempted to minimize them using distance restraints or specifically designed buffer parameters [19–21]. However, restraints themselves alter the free energy and are therefore typically removed during the subsequent refinement of the correction potential at pH = p*K*_a_.

In summary, buffer–solute interactions contribute to the correction potential obtained for the neutral reference system and, if associated with long-lived configurations, may also cause convergence problems. The infinite-dilution reference avoids these complications by parameterizing the titratable molecule and the buffer ion separately, thereby excluding buffer–solute interactions from the reference state by construction. For the present MC3 system, the close agreement between the titration curves obtained with the two reference approaches indicates that buffer–solute interactions have only a minor influence on the predicted protonation behavior in this specific case.

### Structural comparison of CpHMD and conventional MD simulations with experiment

Having established the protonation behavior of the MC3/POPC monolayer, we next assess whether CpHMD also reproduces its experimentally observed structure. As a reference, we use conventional MD simulations following the experimentally informed approach of Grava et al. [28], in which both the area per lipid and the degree of protonation are imposed based on experimental data. In contrast, the CpHMD simulations employ only the average experimental area per lipid, while the protonation equilibrium is determined directly from the simulations at the specified pH.

At pH 5 and 7.5, the GIXOS profiles calculated from CpHMD simulations employing the IBC scheme and the infinite-dilution reference are nearly identical to those obtained from conventional MD simulations and agree well with the experimental data (Fig. 6A). The component-resolved electron density profiles underlying the scattering data reveal very similar spatial distributions of protonated MC3 head groups, while minor differences are observed for deprotonated MC3 (Fig. 6 B,C). These differences have little impact on the calculated scattering profiles. In both simulation approaches, protonated MC3 headgroups extend further into the aqueous phase, whereas deprotonated MC3 headgroups preferentially reside deeper within the monolayer. This protonation-dependent spatial organization is consistent with the segregation of neutral ionizable lipids towards the hydrophobic interior reported in previous studies [28, 44].

**Figure 6.**
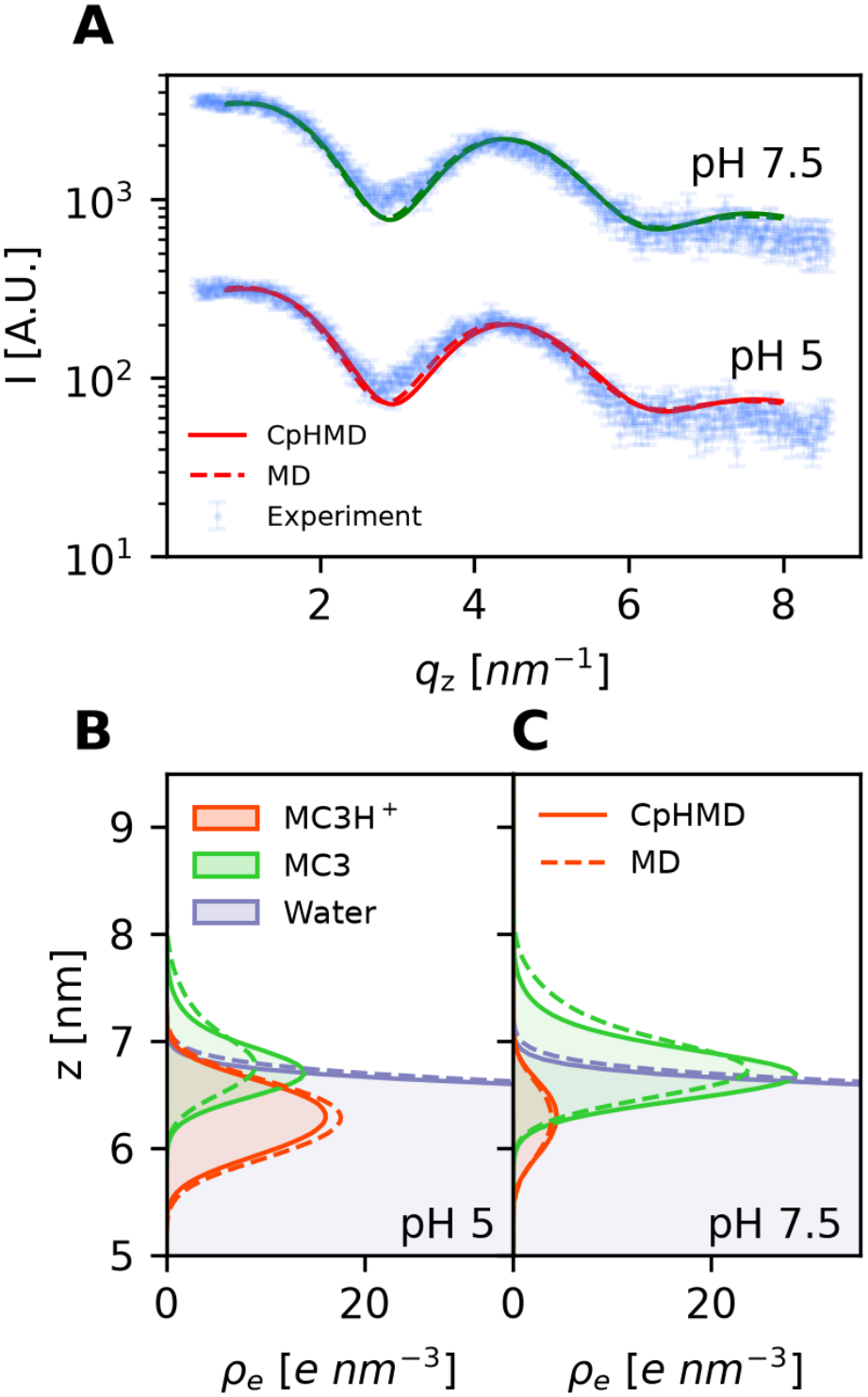
Structural comparison of CpHMD and experimentally informed conventional MD simulations. **(A)** Experimental GIXOS profiles of MC3/POPC monolayers at pH 5 and 7.5 (blue) compared with profiles calculated from CpHMD simulations employing the IBC scheme and the infinite-dilution reference (solid lines) and conventional MD simulations with fixed protonation states (dashed lines). **(B**,**C)** Corresponding component-resolved electron density profiles along the monolayer normal at pH 5 **(B)** and pH 7.5 **(C)**. Protonated MC3 headgroups, deprotonated MC3 headgroups, and water are shown in red, green, and purple, respectively.

Taken together, these results demonstrate that, at the experimentally imposed area per lipid, CpHMD reproduces the structural features captured by experimentally informed conventional MD simulations without requiring prior knowledge of the protonation degree of MC3 in the monolayer.

## 4 Conclusion

In ionizable lipid assemblies, protonation equilibria are intrinsically coupled to the local electrostatic environment and molecular organization. Charge regulation can therefore give rise to protonation behavior that deviates substantially from the Henderson–Hasselbalch limit and cannot be captured by a simple shift in the intrinsic p*K*_a_. By explicitly accounting for the coupling between protonation states and molecular configurations, CpHMD provides a particularly suitable approach for investigating such systems.

Our results demonstrate, however, that maintaining overall charge neutrality alone is not sufficient to accurately capture charge regulation. The microscopic representation of the neutralizing charges is critical, and validation against experimental data should extend beyond the apparent p*K*_a_ to include the shape of the titration curve. Based on our findings, we recommend the individual buffer-coordinate scheme for future simulations of ionizable lipid systems. Although both correction-potential reference states yield similar results for the present system, the infinite-dilution reference directly corresponds to the thermodynamic definition of the intrinsic p*K*_a_ and excludes contributions from buffer–solute interactions during parameterization.

The agreement with experimental protonation and scattering data highlights the predictive potential of CpHMD and provides a methodological foundation for investigating the interplay between protonation equilibria and pH-dependent structural transitions in more complex lipid assemblies, particularly lipid nanoparticles.

## Acknowledgements

This work was supported by the German Federal Ministry of Research, Technology and Space (BMFTR) under grant number 05K26WAA within the framework of the Swedish-German research collaboration Röntgen-Ångström Cluster (RAC) and by the research support program (Forschungspotenziale besser nutzen!) of the University of Augsburg. The authors thank Emanuel Schneck, Sebastian Falkner and Miriam Grava for fruitful discussions. The authors gratefully acknowledge the scientific support and HPC resources provided by the Erlangen National High Performance Computing Center (NHR@FAU) of the Friedrich-Alexander-Universität Erlangen-Nürnberg (FAU) under the NHR projects b119ee and b253ee, as well as the HPC resources provided by the LiCCA HPC cluster of the University of Augsburg, co-funded by the Deutsche Forschungsgemeinschaft under Project-ID 499211671.

## Supporting Information

Workflow for parameterization of the correction potential; derivation of the theoretical charge-regulation model; direct buffer-coupling scheme; time evolution of the protonation degree; influence of the buffer biasing potential on protonation equilibria; CpHMD input parameters. CpHMD simulation input files are available at https://git.rz.uni-augsburg.de/cbio-gitpub/cphmd-monolayer.

