## Supporting Information for "Charge Regulation in Ionizable Lipid Systems: Benchmarking Constant-pH Molecular Dynamics against Experimental Data"

*Email: nadine.schwierz@physik.uni-augsburg.de


#### Contents



| | | |
|---|---|---|
| **1** | **Proposed workflow for parameterization of the infinite-dilution correction potential** | **2** |
| **2** | **Theoretical model** | **2** |
| **3** | **Direct Buffer-Coupling** | **4** |
| **4** | **Time evolution of the protonation degree** | **6** |
| **5** | **Influence of biasing potential of buffer $\lambda_{\mathrm{B}}$ coordinates on the protonation states** | **7** |
| **6** | **CpHMD input parameters** | **7** |

### 1 Proposed workflow for parameterization of the infinite-dilution correction potential

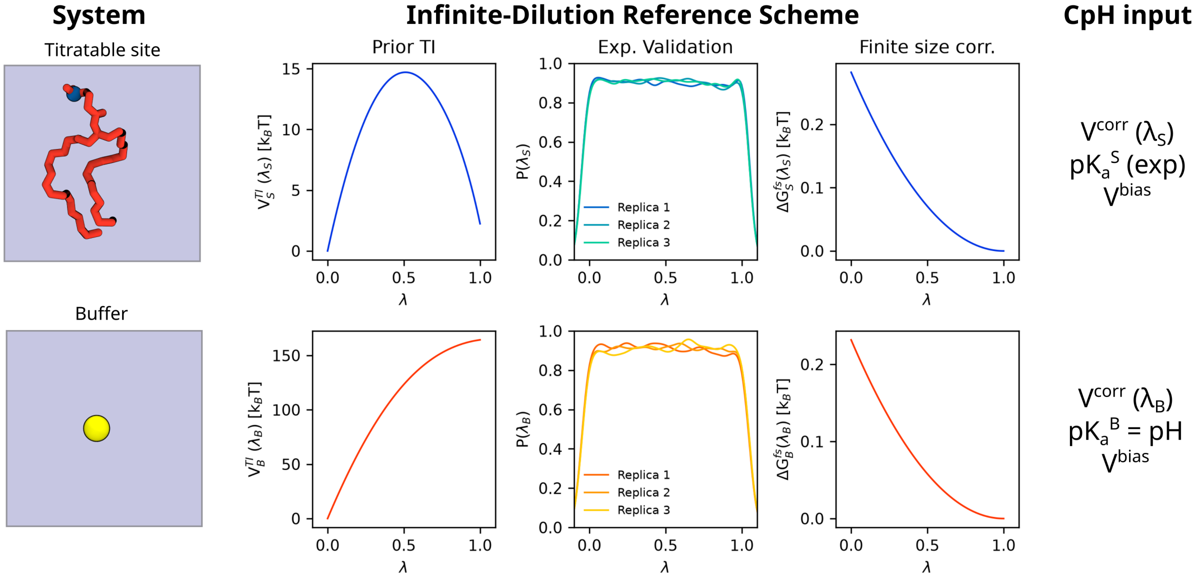



Figure S1: Parameterization of the correction potential following the infinite-dilution correction scheme is a 3 step process performed on the model ionizable lipid-water and buffer-water systems independently. First, the force-field contribution to change in protonation at infinite dilution is computed via thermodynamic integration, and a high order polynomial fit to the resulting $\lambda$-dependent potential derivative $\mathrm{d}V/\mathrm{d}\lambda$ is obtained which serves as input for the constant pH simulations. Second, these coefficients are validated by unbiased simulations of the model systems at $\mathrm{pH} = \mathrm{p}K_\mathrm{a}$, confirming uniform sampling of all lambda states. Finite-size corrections are then applied to obtain the final value of the correction potential. This potential, combined with the experimental reference $\mathrm{p}K_\mathrm{a}$ and biasing potential height, is used as input for accurate constant pH molecular dynamics.

### 2 Theoretical model

The theoretical model builds on the previous treatments of charge regulation in weak polyelectrolytes within the Debye–Hückel approximation by Netz [1]. Owing to the effectively infinite lateral extent of lipid monolayers, a mean-field approximation is employed to describe the collective protonation behavior of the ionizable lipids. The mean-field treatment follows the framework developed by Burak and Netz for charge regulation of weak polyelectrolytes [2], and is adapted here for a two-dimensional lipid monolayer at an air/water interface to determine the average degree of protonation.

The protonation equilibrium of the basic lipids species is described by

$$\mathrm{MC3^0 + H_3O^+ \rightleftharpoons MC^+ + H_2O}.$$

Using the law of mass action, and defining $\mathrm{pH} = -\log[\mathrm{H_3O^+}]$ and $\mathrm{p}K_\mathrm{a} = -\log K_\mathrm{a}$, the protonation degree at infinite dilution is given by the Henderson–Hasselbalch equation

$$\alpha = \frac{1}{1 + 10^{\mathrm{pH} - \mathrm{p}K_\mathrm{a}}}.$$

To account for electrostatic interaction between the ionizable headgroups at the air/water interface, the generalized Debye–Hückel interaction [3], including both, the screening of the interaction of the charges due to the salt concentration in the bulk phase and the interaction of the charges with the corresponding image charges, is used. For two unit charges at the positions $\mathbf{r}$ and $\mathbf{r}'$, this interaction given is units of $k_\mathrm{B}T$ is

$$v_\mathrm{DH}(\mathbf{r}, \mathbf{r}') = \ell_\mathrm{B} \frac{\mathrm{e}^{-\kappa|\mathbf{r}-\mathbf{r}'|}}{|\mathbf{r}-\mathbf{r}'|} + \ell_\mathrm{B} \frac{\mathrm{e}^{-\kappa\sqrt{(\mathbf{r}-\mathbf{r}')^2+4zz'}}}{\sqrt{(\mathbf{r}-\mathbf{r}')^2+4zz'}}.$$

Here, $\ell_\mathrm{B} = e^2/(4\epsilon_0\epsilon_\mathrm{r}k_\mathrm{B}T)$ denotes the Bjerrum length and $\kappa^{-1} = 1/\sqrt{4\ell_\mathrm{B}q^2c^2}$ the Debye-screening length, with the salt concentration $c$, the charge of the salt ions $q$ and the relative dielectric constant of the bullk medium $\epsilon_\mathrm{r}$. The coordinates $z$ and $z'$ denote the distances of the charges from the dielectric interface. Note that the approximation for substrates with low dielectric constants is used, as it is appropriate in the case of an air/water interface, where the dielectric constant of air is significantly smaller then the dielectric constant of water [3].

The self-interaction of a unit charge with its image, subtracting the divergent bare Coulomb-contributions, is given by

$$v_\mathrm{self}^\mathrm{DH}(z) = -\frac{1}{2}\ell_\mathrm{B}\kappa + \ell_\mathrm{B}\frac{\mathrm{e}^{-2\kappa z}}{4z}.$$

The first part represents the bulk contribution, whereas the second term is the contribution arising from the dielectric interface. The latter is positive and therefore increases the free-energy cost of charging a lipid close the the low-dielectric substrate.

To model a lipid monolayer, a $N \times N$ square lattice of ionizable lipids is considered. The distance between titrable sites is set to $a = 1.92\,\mathrm{nm}$, corresponding to the simulations of Grava *et al.*[4], assuming a homogeneous distribution of the ionizable MC3 lipids on an even grid. The ionizable headgroups are located at the distance $D$ from the air/water interface. Within this model, $D$ is the only free parameter. If no homogeneous distribution of the ionizable lipids in the monolayer can be assumed, $a$ might also be chosen as additional free parameter. Each lattice site $i$ is characterized by an occupation variable $s_i = 0, 1$. The partition function of this model is given by

$$Z = \sum_{\{s_i\}=0,1} \mathrm{e}^{-H}$$

with the Hamiltonian (in units of $k_\mathrm{B}T$)

$$H = \mu \sum_i s_i + \sum_{i>j} s_i s_j v_\mathrm{DH}(\mathbf{r}, \mathbf{r}').$$

For a planar monolayer with all charges located at $z = D$, the pair interaction only depends on the the lateral separation between the sites and can therefore be written as $v_\mathrm{DH}(\mathbf{r}, \mathbf{r}') = v_\mathrm{DH}(\sqrt{(x-x')^2+(y-y')^2})$. The chemical potential $\mu$ is determined by combining the protonation free energy in the infinite dilution limit with the image-charge contribution

$$\mu = -\ln(10)(\mathrm{p}K_\mathrm{a} - \mathrm{pH}) + \ell_\mathrm{B}\frac{\mathrm{e}^{-2\kappa D}}{4D}. \tag{1}$$

The bulk self-energy contribution $(-\ell_\mathrm{B}\kappa/2)$ does not appear in Eq. 1, as the contribution of the charged site and the $\mathrm{H_3O^+}$ ion cancel each other for basic titratable sites. In addition, the hydronium ions are assumed to remain sufficiently far from the interface that their interaction with their own image charges can be neglected.

To obtain the equilibrium protonation degree $\alpha$, a single-site Hamiltonian of the form

$$H_0 = h \sum_i s_i$$

with the variational parameter $h$ is defined. Introducing the variational free energy per lipid

$$f_\mathrm{var} = f_0 + \frac{\langle H - H_0 \rangle_0}{N^2}$$

where $f_0 = -\ln(1 + \mathrm{e}^{-h})$ is the free energy per site and $\langle \cdot \rangle_0$ is the average with respect to the variational Hamiltonian, the free energy within the mean-field approximation is obtained as $f_{\mathrm{MF}} = \min_h f_{\mathrm{var}}$. Substituting $\alpha = \partial f_0 / \partial h = 1/(1 + \mathrm{e}^h)$ and subsequently minimizing with respect to $\alpha$ yields the self-consistency equation

$$-\mu = \ln\left(\frac{\alpha}{1 - \alpha}\right) + \alpha\Delta \tag{2}$$

for the protonation degree $\alpha$. Using the translational invariance of monolayers, the charge-regulation parameter is given by

$$\Delta = \sum_{(m,n) \neq (0,0)} v_{\mathrm{DH}}(a\sqrt{m^2 + n^2}).$$

By truncating the summation of the charge regulation parameter to a reasonable large number, Eq. 2 can be numerically inverted using the know chemicial potential given in Eq. 1. The free parameter $D$ is determined by fitting the titration curve resulting from Eq. 2 to previously reported experimental measurements of MC3/POPC monolayers by Grava *et al.* [4]. There, a protonation degree of 67.5% at pH 5 and 14.5% at pH 7.5 was reported. The fit of the titration curve to these experimental values suggests a distance of $D = 0.035\,\mathrm{nm}$ between the ionizable headgroups and the dielectric interface.

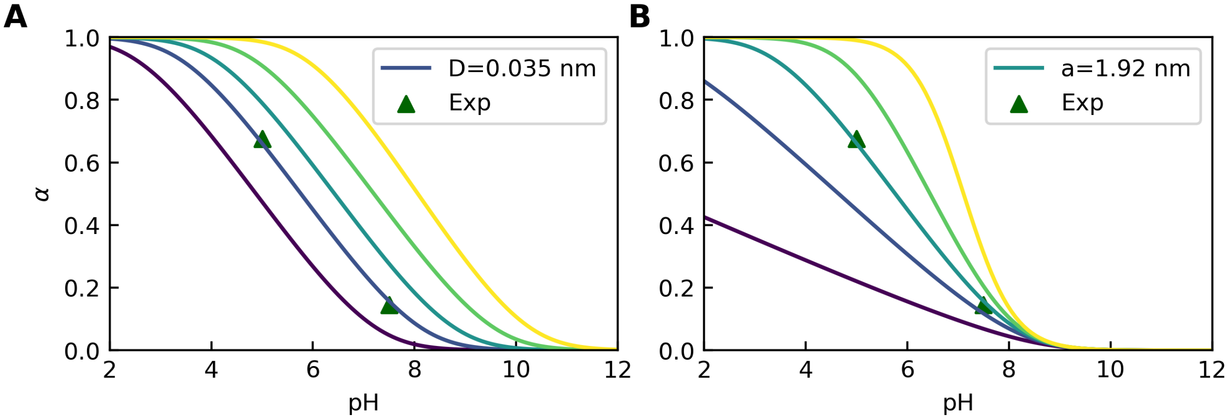


Figure S2: Degree of protonation $\alpha$ as a function of pH obtained from the theoretical model for **(A)** varying interfacial distance $D$ while keeping the lattice spacing $a$ constant at 1.92 nm and **(B)** varying lattice spacing $a$ while keeping the interfacial distance $D$ constant at 0.035 nm. The experimentally derived protonation degrees at pH 5 and 7.5 are represented by the green triangles

### 3 Direct Buffer-Coupling

An alternative charge-neutralization strategy tested in this work involves coupling the $\lambda$-coordinate of each individual buffer ion to the $\lambda$-coordinate of a single ionizable lipid. Each buffer ion-lipid pair is constrained to remain charge-neutral individually, ensuring that every ionizable lipid remains associated with a specific counterion throughout the simulation. This strategy was originally proposed by Wallace and Shen [5]. As the direct coupling between a titratable site and its corresponding buffer ion forms the basis of this charge-neutralization strategy, we refer to this implementation as *direct buffer-coupling* (DBC). Similar to the GCP and IBC schemes, the reference $\mathrm{p}K_{\mathrm{a}}$ of the buffer ions is set to the simulation pH for the DBC scheme and the biasing potential applied to the buffer ions is the same as the titratable sites.

Since simulations employing the DBC strategy yielded protonation degrees that deviated significantly from experimentally validated values, as shown in Fig. S3, this charge-neutralization strategy was not pursued further.

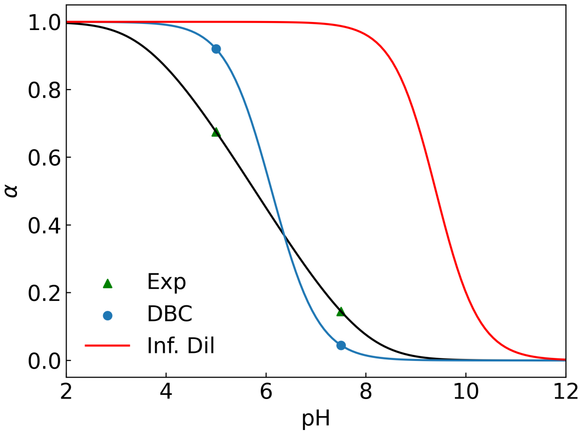


Figure S3: Protonation states obtained from the CpHMD simulations using the DBC charge-neutralization scheme (blue) compared with experimentally determined protonation states (green). The theoretical model was fitted to the simulation data, with parameters $a$ and $D$ used as fitting parameters.

Although the DBC simulations were performed using a slightly smaller system size with an area per lipid of $0.69\,\mathrm{nm}^2$ in contrast to $0.74\,\mathrm{nm}^2$ used for the other charge-neutralization strategies, the resulting protonation states can still be directly compared to the experimental results, as changes of the system size at this magnitude can be neglected. While the DBC simulations successfully reproduce the shift of the titration curve to a similar apparent $\mathrm{p}K_\mathrm{a}$ value, they fail to correctly capture the change in slope of the titration curve, similar to the GCP scheme. Therefore, the general use of the DBC scheme is not recommended.

### 4 Time evolution of the protonation degree

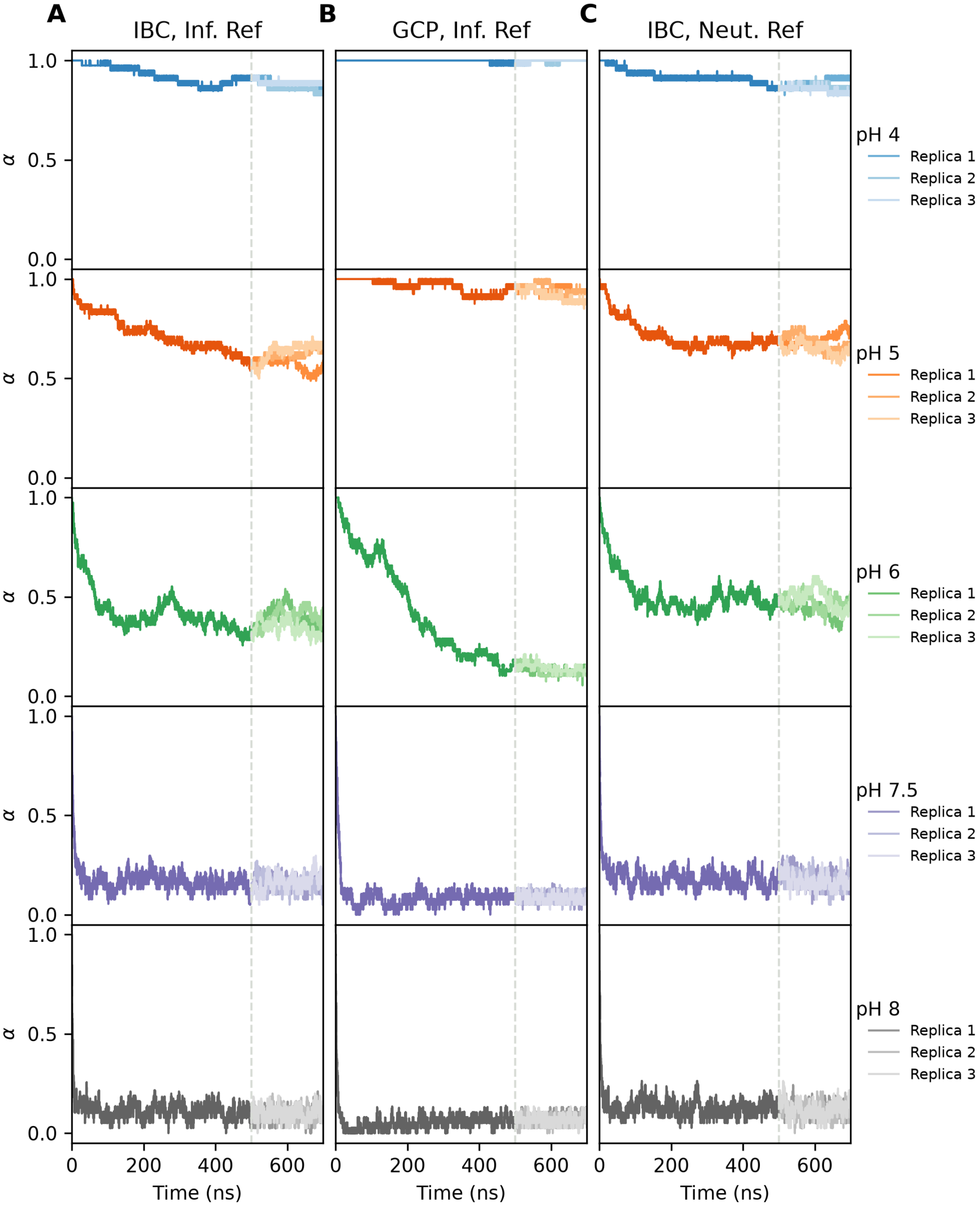


Figure S4: Time evolution of the degree of protonation $\alpha$ of the MC3/POPC monolayer simulated with the **(A)** IBC charge-neutralization scheme and infinite-dilution correction potential reference, **(B)** GCP charge-neutralization scheme and infinite-dilution reference and **(C)** IBC charge-neutralization scheme and neutral reference for 5 different pH values over a 700 ns time window. From the monolayer configuration at 500 ns, three independent simulations were performed and the resulting degree of protonation of the independent runs are shown in different shades of the original color

### 5 Influence of biasing potential of buffer $\lambda_{\mathrm{B}}$ coordinates on the protonation states

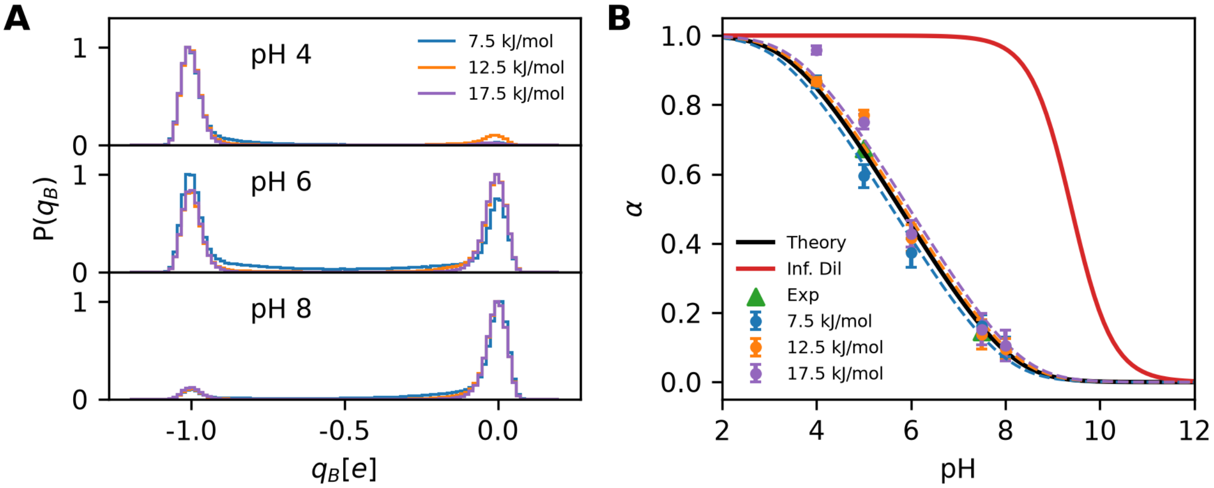


Figure S5: **(A)** Probability distribution of the buffer charge $q_{\mathrm{B}}$ for different values of the biasing potential height at pH 4, 6, and 8. **(B)** MC3 titration curves corresponding to different biasing potential heights of buffer $\lambda_{\mathrm{B}}$ coordinates compared with experiment (green), the charge regulation model (black), and the Henderson–Hasselbalch prediction for isolated MC3 at infinite dilution (red). Dashed lines connecting the simulation data are obtained from the charge regulation model.

### 6 CpHMD input parameters

Table S1: Input parameters used in CpHMD simulations of MC3/POPC monolayers. Polynomial coefficients are listed in descending order of polynomial degree, from $\lambda^7$ to $\lambda^0$

| | |
| --- | --- |
| **MC3** | |
| $\mathrm{d}V/\mathrm{d}\lambda$ coefficients | 2155.852, -7987.461, 11040.262, -7464.634, 2744.927, -545.581, -230.897, 141.696 |
| $\mathrm{p}K_{\mathrm{a}}$ | 9.4 |
| $\mathrm{V}^{\mathrm{bias}}$ | 7.5 kJ $\mathrm{mol}^{-1}$ |
| Reference state | Infinite-Dilution |
| **Buffer** | |
| $\mathrm{d}V/\mathrm{d}\lambda$ coefficients | 22.578, -639.756, 1304.53, -911.558, 571.706, -338.381, -775.955, 812.586 |
| $\mathrm{p}K_{\mathrm{a}}$ | pH |
| $\mathrm{V}^{\mathrm{bias}}$ | 7.5 kJ $\mathrm{mol}^{-1}$ |
| Reference state | Infinite-Dilution |
